# Same name, different entity: disambiguating genes and proteins with pretrained language models: a CoDiet study

**DOI:** 10.64898/2026.12.10.772935

**Authors:** Yajie Gu, Thomas Rowlands, Antoine D. Lain, Donghee Choi, Marek Rei, The CoDiet consortium, Joram M. Posma, Tim Beck

## Abstract

Gene and protein entities often share the same name in biomedical documents, making their disambiguation a challenging task for automatic named entity recognition (NER) systems. Most existing biomedical corpora either group genes and proteins into one category or use overlapping annotations, rather than considering them as separate entity types. We use the CoDiet corpus, one of the few biomedical resources that annotates genes and proteins separately, to evaluate gene and protein disambiguation using several BERT-based pretrained models, including an independent evaluation on a private Gold CoDiet subset. The best performing model, BioLinkBERT (base), achieves an F1 score of 0.83 for gene and protein disambiguation on the public CoDiet test set, while BioLinkBERT (large) achieves 0.75 on the private Gold subset. We compare their performance with JNLPBA, a widely used biomedical NER corpus. Models disambiguate protein entities more accurately than gene entities since more protein annotations are available during training. Cross-corpus evaluation shows a large performance gap for gene entities under strict matching, but this gap becomes much smaller under relaxed matching, due to the different annotation guidelines between these two corpora. CoDiet and JNLPBA also differ in entity domain focus, which may further limit how well models generalise across corpora.

## INTRODUCTION

Genes and the corresponding proteins are involved in disease, diet/nutrition, and drug research. Recognising gene and protein entities in biomedical literature plays an essential role for tasks like information retrieval (Stapley and Benoit, 2000; Lee et al., 2016), building biomedical knowledge graphs (Murali et al., 2023), and pathway discovery (Ng and Wong, 1999; Wu et al., 2013). Named entity recognition (NER) is fundamental in extracting key information from biomedical literature. In recent years, pretrained language models, *e*.*g*., BERT-based encoders (Devlin et al., 2019), have been widely applied in biomedical NER, especially by classifying each entity type into a separately defined category.

Gene and protein entities often share the exact same name in biomedical text. It is challenging, even for human experts, to distinguish between the mentions of actual gene sequences and the expressed proteins of the same gene (Hatzivassiloglou et al., 2001). The HUGO Gene Nomenclature Committee (HGNC, 2026) recommends using standardised names and symbols to identify genes within the scientific community. The use of italics for symbols denoting genes, mRNAs, and alleles is encouraged to distinguish them from encoded proteins, which are referred to using the same nonitalicised gene symbol (Seal et al., 2026). For example, the italic term *PDCD1* indicates the gene, whereas the nonitalic term PDCD1 refers to the encoded protein (Fujiyoshi et al., 2021). In mouse and rat, the same convention applies but only the first letter is capitalised, *e*.*g*., *Igf1* for the gene and IGF1 for the protein (Molecular Human Reproduction, 2026). However, this standard is not strictly enforced. Some journals do not support italicised formatting, so it is not universal in the biomedical literature. Moreover, this formatting difference is rarely preserved in the corpora used for natural language processing (NLP) tasks. Text is typically extracted as plain strings during corpus building, such as in the BioC format (Comeau et al., 2013), which does not preserve italics. Standard tagging schemes, *e*.*g*., the Inside-Outside-Beginning (IOB) tagging scheme (Ramshaw and Marcus, 1995), do not encode font information. Therefore, gene and protein mentions, *e*.*g*., PDCD1, share the exact same textual string, and models must depend on contextual information rather than formatting to disambiguate them.

Most existing biomedical NER corpora and pipelines do not address this ambiguity directly. They group gene and protein into a single category (Yu et al., 2002) or use overlapping annotations between these two types, rather than enforcing a specific classification between them. In this work, we aim to fill the gap by using the CoDiet corpus (Lain et al., 2026), which includes separate annotations for gene and protein entities from full-text biomedical documents. We benchmark several pretrained language models on this disambiguation task, evaluate their performance within and across corpora, and analyse the misclassification between gene and protein entities. Our contributions are: (1) a comprehensive evaluation for gene/protein disambiguation; (2) a cross-corpus evaluation of how BERT-based models generalise under different annotation guidelines; (3) an analysis of potential reasons behind the performance gap in gene and protein disambiguation, such as entity length and term overlap between corpora.

## RELATED WORK

Biomedical NER has been widely studied, and several benchmark corpora have been proposed, focusing on various entity types, including genes, chemicals, diseases, etc. The GENIA corpus (Kim et al., 2003), consisting of 2,000 MEDLINE abstracts, annotates 36 semantic entity types. The JNLPBA 2004 shared task (Collier et al., 2004) is derived from GENIA and simplifies these types into five broader categories: protein, DNA, RNA, cell line and cell type. The CRAFT corpus (Bada et al., 2012; Verspoor et al., 2012; Cohen et al., 2017) contains 67 full-text articles and provides annotations mapped to different biomedical ontologies, *e*.*g*., Entrez Gene, Protein Ontology and Cell Ontology. For gene-specific tasks, GENETAG (Tanabe et al., 2005), BC2GM (Smith et al., 2008), NLM-Gene (Islamaj et al., 2021), and PROGENE (Faessler et al., 2020) focus on gene or protein mention recognition, while BioRED (Luo et al., 2022), annotated from 600 PubMed abstracts, defines six categories: gene, chemical, disease, variant, species and cell line.

However, most of these corpora do not explicitly distinguish between gene and protein entities. In CRAFT, a single text span may be annotated with both gene and protein types, though it labels Entrez Gene and the Protein Ontology independently. This overlap and multi-labelling make disambiguation difficult. GENETAG, BC2GM and NLM-Gene treat gene and protein as a single category, and PROGENE distinguishes several protein subtypes but does not separate gene and protein as distinct categories. In BioRED, the “gene” category includes genes, proteins, mRNA and other gene products. The Europe PMC Annotated Full-text Corpus (EPMCA) also annotates gene and protein mentions as a single “Gene/Protein” category on 300 full-text articles (Yang et al., 2023). None of these are well-suited to gene and protein disambiguation.

Gene and protein entities are often homographs in biomedical text, as the same string can represent either a gene or its corresponding protein (Hatzivassiloglou et al., 2001). This ambiguity makes fine-grained entity recognition challenging in biomedical NLP. Early work viewed the problem as a word sense disambiguation (WSD) task. Hatzivassiloglou et al. (2001) proposed one of the first automated systems for assigning protein, gene, or mRNA labels to biological terms in text, examining three machine learning algorithms with contextual features on a nine million word collection of articles. Pahikkala et al. (2005) applied Support Vector Machines (SVMs) with contextual weighting for gene versus protein name disambiguation, focusing on context representation and using context spanning up to the whole abstract instead of narrow context windows. Other studies explored feature selection and context representation for this task. Ginter et al. (2004) introduced a family of classifiers based on ordering and weighting feature vectors from word counts and co-occurrence, finding that weighting by word position in context generated the most accurate predictions. Chen and Al-Mubaid (2006) proposed selecting only high-discriminating context words as features, discarding noisy surrounding words to improve disambiguation quality. Al-Mubaid and Chen (2006) used mutual information for feature selection with SVMs, representing word instances as feature vectors based on neighbourhood context words. However, these approaches relied on traditional machine learning methods and manually designed features, and have not been applied to recent pretrained language models.

Pretrained language models have advanced biomedical NLP. BERT (Devlin et al., 2019) proposed bidirectional pre-training for language representation, improving performance on a broad range of NLP tasks. Most work builds on BERT developed for the biomedical domain. Lee et al. (2020) introduced BioBERT, which continued BERT’s pretraining on PubMed abstracts and PMC full-text articles initialising from BERT’s pretrained weights, showing improvements over general domain BERT on biomedical NER, relation extraction (RE) and question answering. Building on this, Alsentzer et al. (2019) proposed Bio_ClinicalBERT further pretraining on clinical notes, improving performance on clinical NER and natural language inference tasks. Gu et al. (2021) pretrained PubMedBERT from scratch on biomedical text using a domain-specific vocabulary built from PubMed, performing better than models with mixed-domain pretraining. Yasunaga et al. (2022) presented BioLinkBERT, which leverages citation links between PubMed articles during pretraining to capture knowledge across documents, achieving state-of-the-art results on several biomedical NLP benchmarks. To address long sequence biomedical text, Li et al. (2022) developed Clinical-Longformer to extend the maximum input sequence length from 512 to 4096 tokens, which enhanced the ability of modelling long-term dependency. While these models achieved strong performance on biomedical NER tasks, none of them have been evaluated on the gene and protein disambiguation task.

## DATA AND TASKS

### CoDiet Corpus

In this study, we used the CoDiet corpus (Lain and Posma, 2025), a high-quality corpus that annotates 13 biomedical entity categories and has supported tasks including NER (Lain et al., 2026) and RE (Choi et al., 2026). This corpus provides separate labels for gene and protein entities, specifically defined as “geneSNP” and “proteinEnzyme” (details of the annotation guidelines can be found in the original CoDiet paper), which are often merged into a single category in other biomedical datasets. The gene and protein annotations in CoDiet include both human and mouse entities, as diet-related research commonly involves both human and animal models. Unlike many biomedical NLP corpora that are limited to abstracts, CoDiet is built on full-text publications. This means that the same entity may appear in multiple contexts within a single document, which could better capture the ambiguity in gene and protein annotation.

The corpus is divided into public and private subsets. Our work used the publicly accessible gold-standard set (referred to as CoDiet hereafter) for model training and evaluation, with an additional independent evaluation conducted on the private Gold subset. This public subset consists of 450 full-text publications with a total of 314,422 entity annotations, within which the “geneSNP” and “proteinEnzyme” categories represent 5,402 (1.72%) and 19,727 (6.27%) of the total annotations, respectively (the other categories are “dietMethod”, “foodRelated”, “metabolite”, “microbiome”, “diseasePhenotype”, “sampleType”, “dataType”, “methodology”, “modelOrganism”, “populationCharacteristic”, “computational”). The remaining private subset consists of 50 full-text documents with 33,991 annotations, for which category-level statistics are not publicly available.

### Tasks

We focus on context-aware entity disambiguation in biomedical literature. An entity with the exact same textual string can refer to either a gene or a protein within the same document, where the correct classification depends heavily on the surrounding context. We therefore formalise our disambiguation process as a sequence labelling task. Given a sequence of tokens **x** = (*x*_1_, *x*_2_, …, *x*_*n*_), the objective is to assign each token a label from a predefined label set:

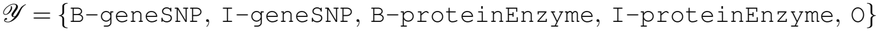

The model jointly recognises entity boundaries and classifies each entity as either a gene or a protein. Formally, the model predicts a label sequence **ŷ** = (*ŷ*_1_, *ŷ*_2_, …, *ŷ*_*n*_) as

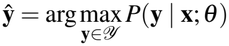

where *θ* denotes the model parameters. This task is particularly challenging as the correct category cannot be determined from the entity string alone, but requires understanding of the surrounding context.

To demonstrate the scale of this ambiguity in the CoDiet corpus, of the 4,011 unique entity terms in “geneSNP” and “proteinEnzyme” annotations, 303 (7.55%) appear in both categories at the corpus level, *i*.*e*., annotated as “geneSNP” in some documents but as “proteinEnzyme” in others. Moreover, 183 unique entity terms show this ambiguity in the same document, found in 76 of 450 documents. Table 1 illustrates representative cases from the CoDiet corpus where the same entity term is annotated differently depending on its context, highlighting the importance of accurate gene and protein disambiguation in biomedical text.

**Table 1.**
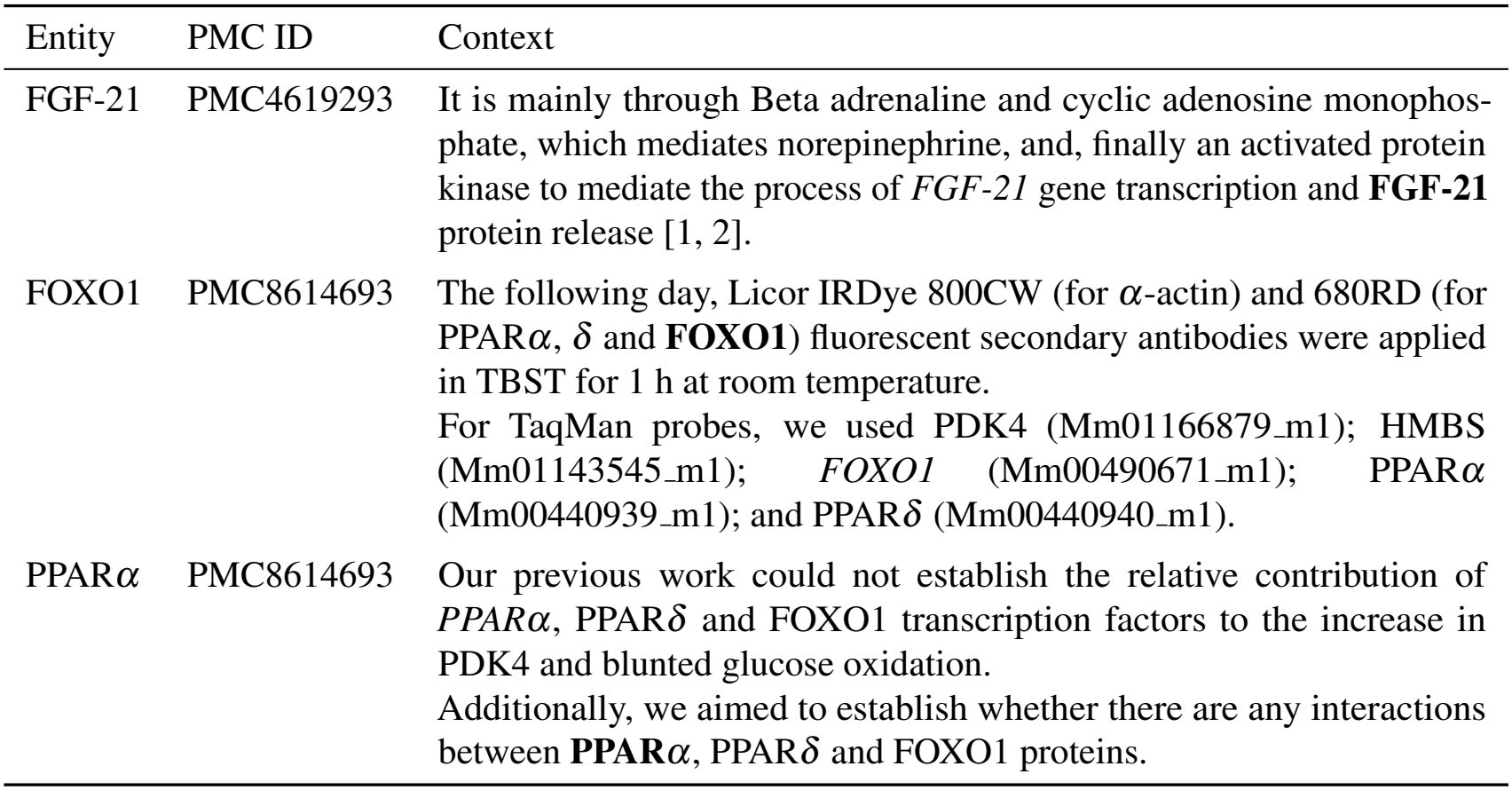
Examples of ambiguous entity terms in CoDiet corpus. *Italic* denotes geneSNP and **bold** denotes proteinEnzyme.

## MATERIALS & METHODS

### Datasets

To investigate the challenge of gene and protein disambiguation in complex contexts, we evaluated a set of state-of-the-art models using the CoDiet and JNLPBA corpora. CoDiet contains 16,945 passages from 450 documents, while JNLPBA is a sentence-level corpus, including 22,402 sentences from 2,404 MEDLINE abstracts. The following preprocessing steps were applied to both corpora before model training. To ensure a consistent comparison, we aligned the original entity labels in both corpora to a unified set of labels. In CoDiet, we mapped “geneSNP” to “gene” and “proteinEnzyme” to “protein”. For JNLPBA, we merged “DNA” and “RNA” labels into “gene”, while “protein” remains unchanged.

We split CoDiet by document, following a 8:1:1 ratio for train, validation, and test sets to ensure that the models are evaluated on unseen text. For JNLPBA, we kept the official train and test split and used 10% of the train set as validation. All models trained on CoDiet (Public) were further evaluated on the private Gold CoDiet subset via a Codabench evaluation task (OmicsNLP, 2025).

As shown in Table 2, JNLPBA entities are generally longer than those in CoDiet. For example, gene entities in JNLPBA average 17.18 characters, compared to 7.42 characters in CoDiet. Protein entities show a similar difference, with averages of 12.55 and 8.90 characters, respectively. CoDiet annotates 13 biomedical entity categories, of which gene and protein annotations occupy only around 8% of the total. JNLPBA, in contrast, annotates five categories, three of which map to gene and protein entities. Therefore, JNLPBA contains approximately twice as many annotated gene and protein entities as CoDiet.

**Table 2.** Summary of gene and protein entity distributions in CoDiet and JNLPBA corpora. Split by data subsets and showing the total number of documents, gene annotations, average length of gene annotations, protein annotations, and average length of protein annotations. For the CoDiet gold private subset, only the total document number is reported publicly to prevent reverse engineering of the labels for prediction optimisation.

| Corpus | Split | n (docs) | Gene Cnt | Gene Avg Len | Protein Cnt | Protein Avg Len |
|---|---|---|---|---|---|---|
| CoDiet-Gold-public | Train | 360 | 3,994 | 7.32 | 16,205 | 8.84 |
|  | Val | 45 | 950 | 7.74 | 1,787 | 9.59 |
|  | Test | 45 | 458 | 7.67 | 1,735 | 8.75 |
|  | Total | 450 | 5,402 | 7.42 | 19,727 | 8.90 |
| CoDiet-Gold-private | Total | 50 | - | - | - | - |
| JNLPBA | Train | 1,800 | 9,325 | 17.05 | 27,803 | 12.28 |
|  | Val | 200 | 1,159 | 17.70 | 2,466 | 13.32 |
|  | Test | 404 | 1,174 | 17.66 | 5,067 | 13.65 |
|  | Total | 2,404 | 11,658 | 17.18 | 35,336 | 12.55 |

Figures 1 and 2 present the entity length distributions for gene and protein entities across all three splits, respectively. For gene entities, CoDiet shows a peak at 4–6 characters, indicating a strong preference for short gene names. JNLPBA displays a more uniform distribution extending to 30+ characters, reflecting a wider annotation span. This distributional divergence remains across all splits, though the CoDiet validation set presents a sharp peak (probability ≈ 0.22) at length 5, which may be due to entity imbalance introduced by the random split of documents. For protein entities, the two corpora show comparable distributions, with both peaking at 4–6 characters. However, CoDiet is concentrated at shorter lengths and JNLPBA has a longer tail for longer entities. These distributions suggest fundamental differences in annotation guidance between the two corpora, which may affect cross-corpus generalisation.

**Figure 1.**
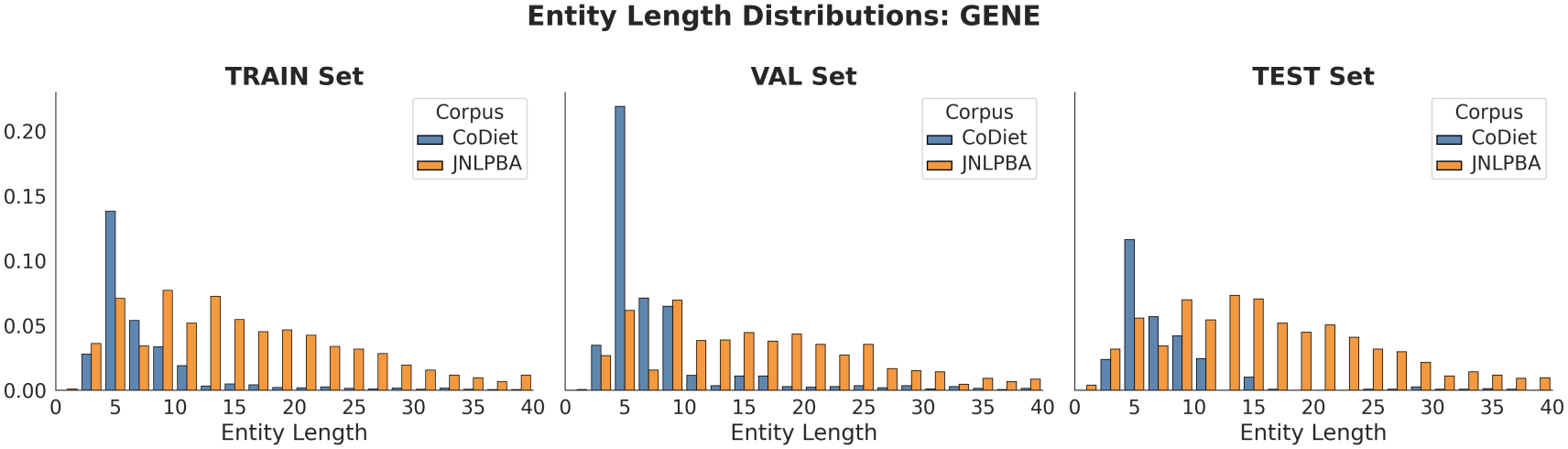
Entity length distributions for gene in CoDiet and JNLPBA corpora across different splits. Distributions are normalised independently per corpus, with a bin width of 2 characters.

**Figure 2.**
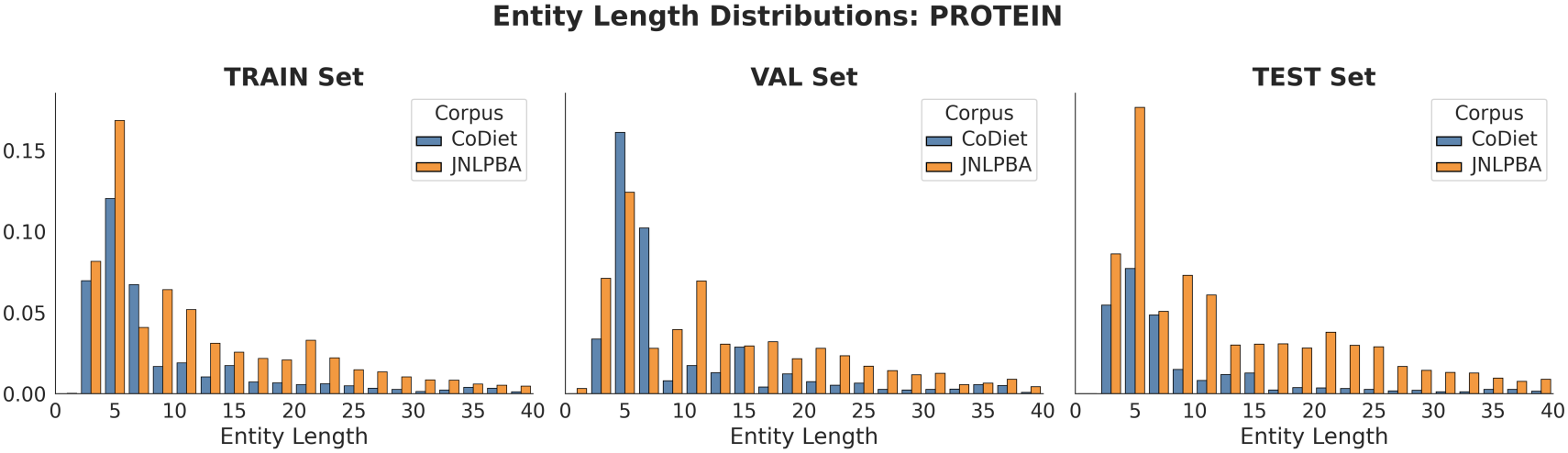
Entity length distributions for protein in CoDiet and JNLPBA corpora across different splits. Distributions are normalised independently per corpus, with a bin width of 2 characters.

### Baseline Models

The following pretrained models are included in our experiments:

- BioBERT (Lee et al., 2020): A BERT-based model pretrained on large-scale biomedical corpora, widely employed as a standard baseline for biomedical NER tasks. Both base and large versions were evaluated.
- Bio_ClinicalBERT (Alsentzer et al., 2019): A further pretrained version of BioBERT on clinical notes to better capture the linguistic characteristics of clinical documentation.
- BioMedBERT (Gu et al., 2021): A biomedical language model pretrained from scratch on PubMed abstracts and PubMedCentral full-text articles.
- Clinical-Longformer (Li et al., 2022): A Longformer-based architecture pretrained on large-scale clinical notes, employing sparse attention to process long clinical sequences beyond the context length of standard transformers.
- BioLinkBERT (Yasunaga et al., 2022): A model that leverages document link knowledge during pretraining to enhance contextual understanding across documents. Both base and large versions were evaluated.

### Evaluation Metrics

The gene and protein disambiguation performance was evaluated using precision, recall and F1 score. Precision measures the proportion of correctly identified entities out of all predicted entities, and recall measures the proportion of true entities that are correctly identified out of all ground truth entities. The F1 score is calculated as the harmonic mean of precision and recall. All metrics are computed at the entity level. We report these metrics under two matching criteria: strict and relaxed. Under strict matching, a predicted entity is only correct if its boundaries and type exactly match a ground-truth entity annotation. Under relaxed matching, a predicted entity is correct if it has the same type as a ground-truth entity and overlaps with it by at least one token, even if the boundaries do not exactly match. Each ground-truth entity is matched to at most one predicted entity, and vice versa. Relaxed matching was introduced due to differences in annotation guidelines between CoDiet and JNLPBA.

### Implementation Details

All models were implemented using the HuggingFace Transformers library (version 4.57.6) (Wolf et al., 2020). The experiments were conducted on a single NVIDIA L40S GPU (48GB memory). All models were trained using the AdamW optimiser (Loshchilov and Hutter, 2019) with a learning rate of 3 *×* 10^*−*5^ (a common choice for BERT-based fine-tuning), a batch size of 32, and 10 epochs, except Clinical-Longformer, which used a batch size of 16 due to its longer sequence length. Each CoDiet passage and JNLPBA sentence was treated as an independent input sample. Inputs longer than the maximum token length were split into overlapping windows at sentence boundaries, ensuring no entity was split across segments. To examine the effect of token length on model performance, we evaluated most models at maximum token lengths of 256 and 512. Using the BioBERT base tokenizer as a reference, 27.62% of CoDiet passages exceeded 256 tokens and 3.88% exceeded 512 tokens. JNLPBA sentences were considerably shorter than CoDiet passages, with less than 0.35% exceeding 128 tokens and none exceeding 512 tokens. For Bio_ClinicalBERT, an additional set of 128 tokens was included to align with its pretraining on clinical notes which contain concise context. This setting is also comparable to the short sentence-level inputs in JNLPBA. Clinical-Longformer was evaluated at 1,024 and 2,048 tokens, following its design for long document sequences. The same set of maximum token lengths was applied to both corpora to ensure fair experimental comparison.

## RESULTS

### Within-corpus Evaluation

For within-corpus evaluation, models were trained and tested independently on CoDiet and JNLPBA (Table 3 and Table 4). Table 5 presents results on the private Gold CoDiet subset. The corresponding micro-averaged results for CoDiet (public test set), JNLPBA, and the private Gold CoDiet subset are provided in Supplementary Tables S1, S2, and S3, respectively.

**Table 3.** Entity classification results for gene and protein entity types on the test set of the public CoDiet corpus. All models are trained and evaluated on the public CoDiet corpus. P, R, and F1 represent precision, recall, and F1 score, respectively. Overall refers to the macro-averaged performance of models on both entity types. Best results are in bold, and second highest are underlined.

| Model | Max Len | Overall |  |  | Gene |  |  | Protein |  |  |
|  |  | P | R | F1 | P | R | F1 | P | R | F1 |
|---|---|---|---|---|---|---|---|---|---|---|
| BioBert-base | 256 | 0.787 | 0.779 | 0.783 | 0.803 | 0.755 | 0.778 | 0.771 | 0.803 | 0.787 |
|  | 512 | 0.799 | 0.796 | 0.795 | 0.834 | 0.758 | 0.794 | 0.763 | 0.833 | 0.797 |
| BioBert-large | 256 | 0.741 | 0.787 | 0.762 | 0.692 | 0.803 | 0.743 | 0.790 | 0.771 | 0.780 |
|  | 512 | 0.792 | 0.792 | 0.791 | 0.802 | 0.760 | 0.780 | 0.782 | 0.824 | 0.802 |
| Bio_ClinicalBERT | 128 | 0.747 | 0.708 | 0.727 | 0.748 | 0.721 | 0.734 | 0.745 | 0.696 | 0.720 |
|  | 256 | 0.731 | 0.720 | 0.725 | 0.732 | 0.758 | 0.745 | 0.730 | 0.682 | 0.705 |
|  | 512 | 0.723 | 0.770 | 0.745 | 0.699 | 0.801 | 0.747 | 0.747 | 0.739 | 0.743 |
| BioMedBERT | 256 | 0.807 | 0.831 | 0.819 | 0.816 | 0.795 | 0.805 | 0.799 | 0.867 | 0.832 |
|  | 512 | 0.802 | 0.833 | 0.817 | 0.811 | 0.808 | 0.810 | 0.793 | 0.858 | 0.824 |
| Clinical-Longformer | 1024 | 0.748 | 0.763 | 0.755 | 0.775 | 0.753 | 0.764 | 0.721 | 0.773 | 0.746 |
|  | 2048 | 0.624 | 0.728 | 0.669 | 0.639 | 0.653 | 0.646 | 0.610 | 0.802 | 0.693 |
| BioLinkBERT-base | 256 | 0.804 | 0.825 | 0.814 | 0.824 | 0.808 | 0.816 | 0.784 | 0.841 | 0.812 |
|  | 512 | **0.835** | 0.835 | **0.834** | **0.850** | 0.801 | 0.825 | **0.821** | **0.868** | **0.844** |
| BioLinkBERT-large | 256 | 0.809 | **0.838** | 0.823 | 0.805 | **0.838** | 0.821 | 0.813 | 0.838 | 0.825 |
|  | 512 | 0.819 | 0.812 | 0.815 | 0.843 | 0.819 | **0.831** | 0.795 | 0.805 | 0.800 |

**Table 4.** Entity classification results for gene and protein entity types on the test set of the JNLPBA corpus. All models are trained and evaluated on the JNLPBA corpus. P, R, and F1 represent precision, recall, and F1 score, respectively. Overall refers to the macro-averaged performance of models on both entity types. Best results are in bold, and second highest are underlined.

| Model | Max Len | Overall |  |  | Gene |  |  | Protein |  |  |
|  |  | P | R | F1 | P | R | F1 | P | R | F1 |
|---|---|---|---|---|---|---|---|---|---|---|
| BioBert-base | 256 | 0.643 | 0.763 | 0.697 | 0.628 | 0.715 | 0.669 | 0.657 | 0.811 | 0.726 |
|  | 512 | 0.649 | 0.788 | 0.712 | 0.645 | 0.751 | 0.694 | 0.654 | 0.826 | 0.730 |
| BioBert-large | 256 | 0.670 | 0.783 | 0.721 | 0.678 | 0.743 | 0.709 | 0.662 | 0.823 | 0.734 |
|  | 512 | 0.660 | 0.776 | 0.713 | 0.645 | 0.751 | 0.694 | 0.675 | 0.801 | 0.733 |
| Bio_ClinicalBERT | 128 | 0.628 | 0.790 | 0.700 | 0.629 | **0.774** | 0.694 | 0.627 | 0.807 | 0.705 |
|  | 256 | 0.646 | 0.765 | 0.700 | 0.647 | 0.733 | 0.688 | 0.645 | 0.797 | 0.713 |
|  | 512 | 0.650 | 0.774 | 0.706 | 0.641 | 0.754 | 0.693 | 0.658 | 0.793 | 0.720 |
| BioMedBERT | 256 | 0.682 | 0.791 | 0.732 | 0.683 | 0.764 | 0.721 | 0.681 | 0.819 | 0.744 |
|  | 512 | 0.686 | 0.789 | 0.733 | 0.692 | 0.758 | **0.724** | 0.679 | 0.820 | 0.743 |
| Clinical-Longformer | 1024 | 0.640 | 0.788 | 0.706 | 0.610 | 0.746 | 0.671 | 0.670 | 0.829 | 0.741 |
|  | 2048 | 0.601 | 0.768 | 0.674 | 0.576 | 0.733 | 0.645 | 0.627 | 0.802 | 0.704 |
| BioLinkBERT-base | 256 | 0.670 | 0.798 | 0.728 | 0.665 | 0.755 | 0.707 | 0.676 | 0.840 | 0.749 |
|  | 512 | **0.691** | 0.794 | 0.738 | **0.694** | 0.750 | 0.721 | **0.687** | 0.837 | 0.754 |
| BioLinkBERT-large | 256 | 0.689 | **0.800** | **0.740** | 0.691 | 0.759 | 0.723 | **0.687** | **0.841** | **0.757** |
|  | 512 | 0.680 | 0.789 | 0.730 | 0.681 | 0.751 | 0.714 | 0.678 | 0.828 | 0.745 |

**Table 5.** Entity classification results for gene and protein entity types on the private Gold CoDiet corpus. All models are trained on the public CoDiet and evaluated on the private CoDiet corpus. Results are obtained by submission to Codabench for evaluation. Best results are in bold, and second highest are underlined.

| Model | Max Len | Overall |  |  | Gene |  |  | Protein |  |  |
|  |  | P | R | F1 | P | R | F1 | P | R | F1 |
|---|---|---|---|---|---|---|---|---|---|---|
| Baseline Electrum | - | - | - | - | 0.381 | 0.135 | 0.200 | 0.718 | 0.515 | 0.600 |
| BioBert-base | 256 | 0.729 | 0.636 | 0.678 | 0.655 | 0.529 | 0.585 | 0.803 | 0.743 | 0.772 |
|  | 512 | 0.747 | 0.688 | 0.715 | 0.697 | 0.582 | 0.635 | 0.797 | 0.794 | 0.796 |
| BioBert-large | 256 | 0.713 | 0.692 | 0.701 | 0.615 | 0.661 | 0.637 | 0.812 | 0.724 | 0.766 |
|  | 512 | **0.762** | 0.660 | 0.702 | **0.733** | 0.524 | 0.611 | 0.792 | 0.796 | 0.794 |
| Bio_ClinicalBERT | 128 | 0.644 | 0.553 | 0.595 | 0.507 | 0.460 | 0.482 | 0.781 | 0.645 | 0.707 |
|  | 256 | 0.702 | 0.622 | 0.660 | 0.600 | 0.553 | 0.576 | 0.804 | 0.691 | 0.743 |
|  | 512 | 0.691 | 0.670 | 0.680 | 0.578 | 0.576 | 0.577 | 0.805 | 0.763 | 0.783 |
| BioMedBERT | 256 | 0.745 | 0.719 | 0.732 | 0.659 | 0.648 | 0.653 | 0.830 | 0.790 | 0.810 |
|  | 512 | 0.726 | 0.736 | 0.728 | 0.609 | 0.698 | 0.650 | 0.842 | 0.773 | 0.806 |
| Clinical-Longformer | 1024 | 0.738 | 0.691 | 0.713 | 0.685 | 0.607 | 0.644 | 0.792 | 0.775 | 0.783 |
|  | 2048 | 0.662 | 0.704 | 0.681 | 0.644 | 0.628 | 0.636 | 0.679 | 0.780 | 0.726 |
| BioLinkBERT-base | 256 | 0.740 | **0.755** | 0.746 | 0.658 | **0.736** | **0.695** | 0.821 | 0.774 | 0.797 |
|  | 512 | 0.734 | 0.734 | 0.734 | 0.634 | 0.633 | 0.633 | 0.834 | **0.834** | **0.834** |
| BioLinkBERT-large | 256 | 0.729 | 0.719 | 0.723 | 0.630 | 0.672 | 0.650 | 0.828 | 0.766 | 0.796 |
|  | 512 | 0.757 | 0.741 | **0.748** | 0.671 | 0.695 | 0.683 | **0.844** | 0.786 | 0.814 |

In both the CoDiet and JNLPBA corpora, BioLinkBERT consistently achieved the best overall performance. On the CoDiet corpus, BioLinkBERT-base with a maximum token length of 512 reached the highest overall F1 score of 0.834 among all models. On the JNLPBA corpus, BioLinkBERT-large with a maximum token length of 256 achieved the best overall F1 score of 0.740. This suggests that the ability of BioLinkBERT to capture knowledge from links between documents is particularly beneficial for gene and protein disambiguation.

For both corpora, almost all models achieved higher F1 scores on protein entities than on gene entities. For example, on CoDiet, BioLinkBERT-base (512) achieved a protein F1 of 0.844 compared to a gene F1 of 0.825, and on JNLPBA, BioLinkBERT-large (256) achieved a protein F1 of 0.757 compared to a gene F1 of 0.723. This gap could potentially be explained by the class imbalance observed in Table 2, where protein annotations exceed gene annotations by approximately 3:1, providing a wider range of protein entity contexts during training. Bio_ClinicalBERT and Clinical-Longformer performed comparatively poorly in all settings, suggesting that pretraining on clinical text does not transfer well to this task.

Increasing the maximum token length from 1,024 to 2,048 does not improve performance for Clinical-Longformer, with F1 scores dropping notably in both corpora. This is probably because very few passages or sentences in either corpus actually reach a length of 2,048 tokens, with the extended context window mostly occupied by padding rather than useful information. In contrast, increasing the maximum token length from 256 to 512 generally improves performance on CoDiet, consistent with 27.62% of passages in this corpus exceeding 256 tokens. On JNLPBA, increasing the maximum token length from 256 to 512 has little effect on performance, as only 0.35% of sentences exceed 128 tokens.

For the private Gold CoDiet subset, BioLinkBERT-large (512) achieved the highest overall F1 score of 0.748, as reported in Table 5. Gene F1 scores are lower than protein F1 scores for all models, with a similar gene and protein gap to that seen in the public CoDiet and JNLPBA results. Table 5 also includes the Baseline Electrum, a dictionary matching method using a known dictionary of terms without disambiguation. This baseline is provided as part of the original CoDiet corpus release on Codabench and reported here for reference. No overall results are presented for this baseline as it was originally evaluated on 13 entity categories rather than two. Gene and protein F1 scores are reported for reference, with the baseline achieving a gene F1 of 0.200 and a protein F1 of 0.600, further highlighting the difficulty of gene entity recognition in the CoDiet corpus. Performance is generally lower on this unseen private CoDiet subset, as expected for blind evaluation. Minor differences in evaluation between Codabench and our local evaluation pipeline may contribute to this performance gap.

### Cross-corpus Evaluation

For cross-corpus evaluation, models were trained on one corpus and tested on the other, with per-class results reported in Table 6 and Table 7. The corresponding overall macro- and micro-averaged results are provided in Supplementary Tables S4 and S5, respectively. For reference, Supplementary Table S6 presents the strict metric results for models trained on JNLPBA and evaluated on the private CoDiet subset via the Codabench evaluation task.

**Table 6.** Cross-corpus evaluation results (**strict metrics** - Precision/Recall/F1) for gene and protein entity types across models, reported separately for each entity type. ‘Train *→* Test’ represents the direction of cross-corpus transfer, where the model is trained on one corpus and evaluated on the other. The best results for both CoD *→* JNL and JNL *→* CoD are in bold, and second highest are underlined. CoD = CoDiet; JNL = JNLPBA.

| Model | Max Len | Train→Test | Gene |  |  | Protein |  |  |
|  |  |  | P | R | F1 | P | R | F1 |
|---|---|---|---|---|---|---|---|---|
| BioBert-base | 256 | CoD→JNL | 0.062 | 0.046 | 0.053 | 0.492 | 0.321 | 0.388 |
|  |  | JNL→CoD | 0.094 | 0.225 | 0.132 | 0.302 | 0.578 | 0.397 |
|  | 512 | CoD→JNL | 0.063 | 0.040 | 0.049 | 0.418 | 0.316 | 0.360 |
|  |  | JNL→CoD | 0.193 | 0.391 | 0.258 | 0.371 | 0.579 | 0.452 |
| BioBert-large | 256 | CoD→JNL | 0.057 | 0.082 | 0.067 | 0.467 | 0.264 | 0.338 |
|  |  | JNL→CoD | 0.181 | 0.456 | 0.260 | 0.293 | **0.733** | 0.419 |
|  | 512 | CoD→JNL | 0.065 | 0.055 | 0.060 | 0.502 | 0.328 | 0.397 |
|  |  | JNL→CoD | 0.135 | 0.509 | 0.214 | 0.346 | 0.587 | 0.436 |
| Bio_ClinicalBERT | 128 | CoD→JNL | 0.043 | 0.032 | 0.037 | 0.457 | 0.199 | 0.278 |
|  |  | JNL→CoD | 0.138 | 0.382 | 0.202 | 0.258 | 0.675 | 0.373 |
|  | 256 | CoD→JNL | 0.039 | 0.035 | 0.037 | 0.437 | 0.208 | 0.282 |
|  |  | JNL→CoD | 0.099 | 0.170 | 0.125 | 0.292 | 0.593 | 0.391 |
|  | 512 | CoD→JNL | 0.048 | 0.050 | 0.049 | 0.456 | 0.340 | 0.389 |
|  |  | JNL→CoD | 0.139 | 0.234 | 0.175 | 0.328 | 0.451 | 0.380 |
| BioMedBERT | 256 | CoD→JNL | 0.082 | 0.049 | 0.062 | 0.527 | 0.317 | 0.396 |
|  |  | JNL→CoD | 0.281 | 0.585 | 0.380 | 0.488 | 0.607 | 0.541 |
|  | 512 | CoD→JNL | 0.070 | 0.079 | 0.074 | 0.541 | 0.411 | 0.467 |
|  |  | JNL→CoD | 0.260 | 0.456 | 0.331 | **0.518** | 0.678 | **0.587** |
| Clinical-Longformer | 1024 | CoD→JNL | 0.067 | 0.049 | 0.056 | 0.475 | 0.399 | 0.433 |
|  |  | JNL→CoD | 0.113 | 0.415 | 0.177 | 0.246 | 0.590 | 0.347 |
|  | 2048 | CoD→JNL | 0.043 | 0.060 | 0.050 | 0.382 | 0.414 | 0.397 |
|  |  | JNL→CoD | 0.090 | 0.245 | 0.132 | 0.251 | 0.508 | 0.336 |
| BioLinkBERT-base | 256 | CoD→JNL | 0.067 | 0.048 | 0.056 | 0.558 | 0.248 | 0.343 |
|  |  | JNL→CoD | 0.202 | 0.310 | 0.244 | 0.446 | 0.641 | 0.526 |
|  | 512 | CoD→JNL | 0.066 | 0.056 | 0.061 | **0.560** | **0.426** | **0.484** |
|  |  | JNL→CoD | 0.272 | 0.502 | 0.353 | 0.486 | 0.654 | 0.558 |
| BioLinkBERT-large | 256 | CoD→JNL | 0.065 | 0.071 | 0.068 | 0.449 | 0.201 | 0.278 |
|  |  | JNL→CoD | 0.340 | 0.500 | 0.405 | 0.467 | 0.537 | 0.500 |
|  | 512 | CoD→JNL | **0.086** | **0.081** | **0.083** | 0.484 | 0.220 | 0.303 |
|  |  | JNL→CoD | **0.358** | **0.587** | **0.445** | 0.469 | 0.573 | 0.516 |

**Table 7.** Cross-corpus evaluation results (**relaxed metrics** - Precision/Recall/F1) for gene and protein entity types across models, reported separately for each entity type. ‘Train *→* Test’ represents the direction of cross-corpus transfer, where the model is trained on one corpus and evaluated on the other. The best results for both CoD *→* JNL and JNL *→* CoD are in bold, and second highest are underlined. CoD = CoDiet; JNL = JNLPBA.

| Model | Max Len | Train→Test | Gene |  |  | Protein |  |  |
|  |  |  | P | R | F1 | P | R | F1 |
|---|---|---|---|---|---|---|---|---|
| BioBert-base | 256 | CoD→JNL | 0.407 | 0.287 | 0.336 | 0.734 | 0.472 | 0.575 |
|  |  | JNL→CoD | 0.191 | 0.432 | 0.265 | 0.366 | 0.685 | 0.477 |
|  | 512 | CoD→JNL | **0.497** | 0.295 | 0.370 | 0.686 | 0.512 | 0.586 |
|  |  | JNL→CoD | 0.320 | 0.631 | 0.425 | 0.451 | 0.692 | 0.546 |
| BioBert-large | 256 | CoD→JNL | 0.311 | **0.442** | 0.365 | 0.729 | 0.398 | 0.515 |
|  |  | JNL→CoD | 0.249 | 0.616 | 0.354 | 0.345 | **0.852** | 0.492 |
|  | 512 | CoD→JNL | 0.415 | 0.347 | 0.378 | 0.730 | 0.471 | 0.572 |
|  |  | JNL→CoD | 0.188 | 0.690 | 0.295 | 0.418 | 0.697 | 0.523 |
| Bio_ClinicalBERT | 128 | CoD→JNL | 0.356 | 0.242 | 0.288 | 0.708 | 0.303 | 0.424 |
|  |  | JNL→CoD | 0.210 | 0.563 | 0.306 | 0.315 | 0.814 | 0.454 |
|  | 256 | CoD→JNL | 0.366 | 0.305 | 0.333 | 0.721 | 0.334 | 0.456 |
|  |  | JNL→CoD | 0.263 | 0.432 | 0.327 | 0.366 | 0.732 | 0.488 |
|  | 512 | CoD→JNL | 0.429 | 0.389 | 0.408 | 0.710 | 0.523 | 0.602 |
|  |  | JNL→CoD | 0.282 | 0.461 | 0.350 | 0.445 | 0.604 | 0.512 |
| BioMedBERT | 256 | CoD→JNL | 0.411 | 0.232 | 0.296 | 0.746 | 0.447 | 0.559 |
|  |  | JNL→CoD | 0.368 | **0.749** | 0.494 | 0.583 | 0.716 | 0.643 |
|  | 512 | CoD→JNL | 0.406 | 0.431 | **0.418** | 0.760 | 0.575 | **0.654** |
|  |  | JNL→CoD | 0.370 | 0.633 | 0.467 | **0.606** | **0.779** | **0.682** |
| Clinical-Longformer | 1024 | CoD→JNL | 0.456 | 0.311 | 0.370 | 0.686 | 0.574 | 0.625 |
|  |  | JNL→CoD | 0.177 | 0.635 | 0.276 | 0.318 | 0.752 | 0.447 |
|  | 2048 | CoD→JNL | 0.302 | 0.381 | 0.337 | 0.615 | **0.647** | 0.630 |
|  |  | JNL→CoD | 0.201 | 0.524 | 0.291 | 0.328 | 0.643 | 0.434 |
| BioLinkBERT-base | 256 | CoD→JNL | 0.295 | 0.204 | 0.241 | **0.783** | 0.342 | 0.476 |
|  |  | JNL→CoD | 0.343 | 0.522 | 0.414 | 0.519 | 0.739 | 0.610 |
|  | 512 | CoD→JNL | 0.419 | 0.331 | 0.370 | 0.754 | 0.571 | 0.650 |
|  |  | JNL→CoD | 0.360 | 0.651 | 0.463 | 0.569 | 0.757 | 0.650 |
| BioLinkBERT-large | 256 | CoD→JNL | 0.350 | 0.361 | 0.355 | 0.761 | 0.333 | 0.463 |
|  |  | JNL→CoD | **0.468** | 0.679 | 0.554 | 0.568 | 0.650 | 0.606 |
|  | 512 | CoD→JNL | 0.346 | 0.319 | 0.332 | 0.768 | 0.344 | 0.475 |
|  |  | JNL→CoD | 0.459 | 0.738 | **0.566** | 0.554 | 0.675 | 0.609 |

Under strict matching, as shown in Table 6, cross-corpus gene F1 scores are notably poor across all models and settings, with F1 scores below 0.1 for CoD *→* JNL and ranging from 0.125 to 0.445 for JNL *→* CoD. Neither increasing model capacity (base or large) nor extending token length leads to improved cross-corpus gene F1. In Table 7, relaxed matching significantly improves cross-corpus gene F1 for CoD *→* JNL, where all models score below 0.1 under strict matching. For example, the lowest gene F1 score rises from 0.241 under strict matching to 0.333 under relaxed matching, and the best gene F1 increases from 0.083 under strict matching to 0.418 under relaxed matching. This suggests that gene entity performance is affected by annotation inconsistency between the two corpora. In contrast, cross-corpus protein F1 scores are considerably higher across models under both strict and relaxed matching. For CoD*→*JNL, the best protein F1 score is 0.484 under strict matching and 0.654 under relaxed matching, and for JNL*→*CoD, the best protein F1 score is 0.587 under strict matching and 0.682 under relaxed matching, indicating that protein entities generalise better across corpora.

A notable difference is observed in both Table 6 and 7 for precision and recall between the two transfer directions. For CoD *→* JNL, precision is usually higher than recall, while for JNL *→* CoD, recall is markedly higher than precision. This pattern may be explained by differences in the effective context learnt during training. CoDiet passages are longer than JNLPBA sentences, so models trained on CoDiet process much more non-entity context in each input and may learn to predict more conservatively. When applied to JNLPBA, this could lead to higher precision but lower recall. Conversely, because JNLPBA sentences are shorter than CoDiet passages, models trained on JNLPBA are exposed to much less non-entity context per input. When applied to CoDiet, this may lead the model to overpredict entities, resulting in higher recall but lower precision.

### Analysis

To further investigate the disambiguation errors, we analyse the confusion between gene and protein entity types for models with the best performance during the within-corpus evaluation. Figure 3 presents the confusion matrices for BioLinkBERT-base (512) on CoDiet and BioLinkBERT-large (256) on JNLPBA. In both corpora, gene entities show a higher misclassification rate than protein entities. On CoDiet, 10.9% of predicted gene entities were misclassified as protein, compared to 1.6% of protein entities misclassified as gene. Similar results are observed on JNLPBA, where the gene misclassification rate reaches 11.7%, and the corresponding rate for proteins is only 0.8%. This suggests that gene entities are more challenging to classify correctly.

**Figure 3.**
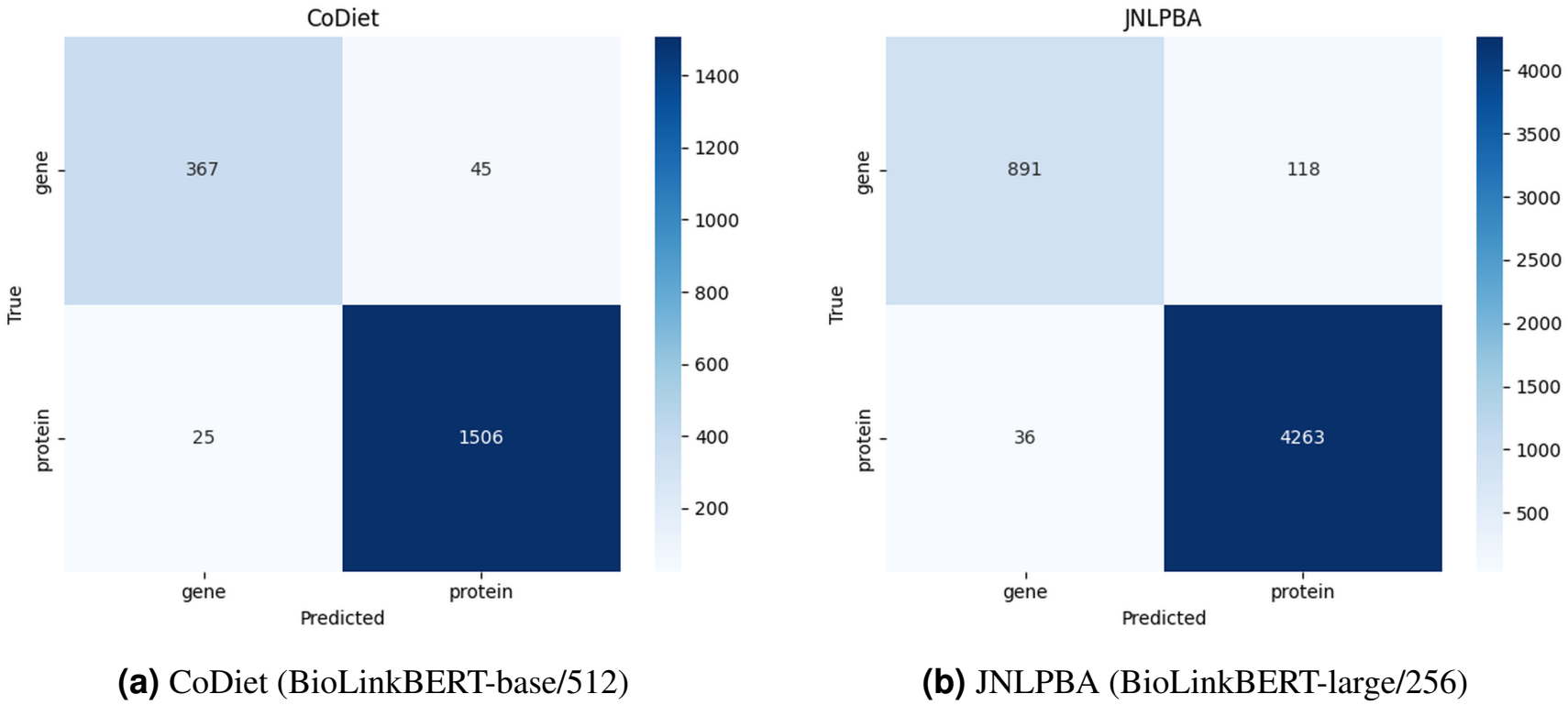
Confusion matrices for gene and protein entity disambiguation under within-corpus evaluation.

To demonstrate the difficulty of disambiguation, we present a representative case in CoDiet where the gene entity was misclassified as protein. The entity *Reg3g* appears in the sentence “In the ileum, the expression of antimicrobial peptides (AMPs) such as C-type lectins (*Reg3g*), phospholipases (Pla2g2a) and *α*-defensin (DefA) were downregulated in WD-fed mice (Fig. 8a)” (PMC6061172). The surrounding context includes the phrase “the expression of”, which is generally associated with gene expression, suggesting that *Reg3g* should be classified as a gene entity. However, the model predicted it as protein, possibly because Reg3g also commonly denotes the corresponding protein, and its context includes the phrase “C-type lectins”. Although the original text italicises *Reg3g, i*.*e*., a typographic rule commonly used to differentiate gene symbols, this information cannot be encoded in plain-text corpus formats and is therefore unavailable to the model.

Similar misclassification is observed in JNLPBA. The entity *tissue factor* was mislabelled as protein in the context: “mps and hela cells subjected to hypoxia (po2 approximately 13 torr) had increased levels of *tissue factor* transcripts (approximately 18 - fold)” (PMC20970). Although the term “transcripts” clearly indicates a gene-related context, the model may be misled by the functional role of *tissue factor*, which more commonly refers to a protein entity. In another case, the entity *il-4 and il-10* was misclassified as protein in the sentence: “anti - cd3 - restimulated t cells (mainly cd8 +) produced il - 2, interferon - gamma (ifn - gamma) and tumour necrosis factor - alpha (tnf - alpha) and low levels of il - 4 and il - 10 transcripts and proteins” (PMC1364083). Despite the use of “transcripts”, which provides a clear gene-related context, the model predicted protein, potentially due to the co-occurrence of the word “proteins” within the same sentence.

These cases highlight a challenge in gene and protein disambiguation: models rely on entity mentions and contextual information, but struggle to resolve conflicts when both gene-related and protein-related information co-occur in the same sentence. This limitation is not corpus-specific, but represents a general complexity in distinguishing gene and protein entities in biomedical text.

These challenges are also demonstrated in the cross-corpus comparison. As presented in Fig. 1 and Fig. 2, gene entities in CoDiet tend to be shorter than those in JNLPBA, indicating differences in annotation span between the two corpora. These differences in entity length distributions help explain the poor cross-corpus generalisation observed for gene entities. Models trained on the concise gene mentions in CoDiet, *e*.*g*., *cd36* and *il1b*, struggle to identify the longer and more complex entities annotated in JNLPBA, *e*.*g*., *cd36 gene promoter* and *il1b promoter fragment*. Table 8 illustrates this difference in annotation guidance, where entities tend to be shorter in CoDiet but longer in JNLPBA. This inconsistency in annotation spans makes it more difficult for models to accurately detect entity boundaries when transferring between corpora. Although protein entities are also annotated with longer spans in JNLPBA, they contain a higher proportion of short entity terms than gene entities, which may partially explain their more stable performance and comparatively higher cross-corpus F1 scores.

**Table 8.** Examples of entity annotation span differences between CoDiet and JNLPBA.

| **(a)** Gene Entities |  | **(b)** Protein Entities |  |
| CoDiet (short) | JNLPBA (long) | CoDiet (short) | JNLPBA (long) |
|---|---|---|---|
| cd36 | cd36 gene promoter | alt | serum ast/alt |
| il1b | il1b promoter fragment | lipase | plasma lipase |
| pomc | pro-opiomelanocortin ( pomc ) gene | globulin | sex-binding globulin |

This is further supported by the relaxed evaluation results in Table 7. The difference in gene entity length between the two corpora is larger than that in protein entity length, so relaxed matching leads to a more significant improvement in gene F1 than in protein F1 when transferring between corpora. Moreover, for CoD *→* JNL, gene F1 increases substantially under relaxed matching compared with strict matching (*e*.*g*., from 0.074 to 0.418 for BioMedBERT), while for JNL*→* CoD, the improvement is comparatively small (*e*.*g*., from 0.445 to 0.566 for BioLinkBERT-large). Models trained on CoDiet predict short gene spans, which are classified as incorrect under strict matching when evaluated against the longer JNLPBA annotations, but are correctly identified under relaxed matching when boundary precision is no longer required. For example, for the gene entity annotated as “*il-6 mrna*”, a model trained on CoDiet predicted only “*il-6*”. This prediction is considered incorrect under strict matching but is counted as correct under relaxed matching. In contrast, models trained on JNLPBA predict longer spans that are more likely to overlap with the shorter CoDiet annotations, so their scores under strict matching are less affected by boundary errors, leading to less improvement under relaxed matching.

Beyond entity length, Table 9 shows limited entity overlap between the two corpora. Only 26 gene entities (1.67%, 0.40% of CoDiet and JNLPBA unique gene terms, respectively) and 301 protein entities (10.92%, 3.01% of CoDiet and JNLPBA unique protein terms, respectively) are shared between CoDiet and JNLPBA. Both corpora contain more unique and shared protein entities than gene entities, since a single gene can produce multiple proteins. This limited overlap suggests that the two corpora cover largely different biomedical domains or follow different annotation guidelines. Furthermore, even among the shared entities, their frequency distributions differ between corpora (see Supplementary Table S7 for details). For example, albumin appears 162 times in CoDiet but only 3 times in JNLPBA. The most frequent entities in each corpus separately also reveal different domains of focus. Table S8 and Table S9 (see Supplementary) show that CoDiet mainly contains terms related to lipid and glucose metabolism, *e*.*g*., insulin, hdl, ldl, and leptin, while JNLPBA focuses on immune-related terms, *e*.*g*., cytokines and transcription factors. This limited overlap, different frequency distributions of shared entities, and the different domain focus of the two corpora further constrain cross-corpus generalisation, as models trained on one corpus are exposed to largely unseen entities in the other.

**Table 9.** Overlap of gene and protein entities between CoDiet and JNLPBA.

|  | Gene | Protein |
|---|---|---|
| CoDiet unique | 1,558 | 2,756 |
| JNLPBA unique | 6,427 | 9,998 |
| Shared (both) | 26 | 301 |

## DISCUSSION

This work demonstrates that gene and protein disambiguation is challenging for several reasons, including entity class imbalance, model input length, and differences in annotation guidelines between corpora. Within the corpora, protein entities are easier to disambiguate than gene entities since a larger number of protein annotations are available during training. Based on the confusion matrix results, gene entities are more often misclassified as protein. The cross-corpus results show that many failed cases in gene disambiguation under strict matching are not because models are unable to recognise the entity, but because the two corpora annotate entity boundaries in different ways. This is supported by the large improvement in gene F1 under relaxed matching, especially for models trained on CoDiet and tested on JNLPBA.

The low entity overlap between CoDiet and JNLPBA and the different domain focus indicate that models trained on CoDiet may learn representations that are concentrated on diet-related domain and do not transfer well to the immune-related topics covered in JNLPBA. This means that increasing model size does not address this domain gap. Some domain alignment may be needed when applying a model trained on a specific corpus like CoDiet to more general biomedical text.

Accurate gene and protein disambiguation benefits biomedical research on disease, diet, and drug studies, which depend on correctly linking genes to their corresponding proteins. The CoDiet corpus is built from full-text literature, and our results show that pretrained language models can learn to disambiguate gene and protein entities reasonably well within this corpus. Our work can support tasks such as building knowledge graphs that connect dietary genes and proteins to health conditions, extracting gene-protein relationships from nutrition research, or improving literature review tools used in research on diet-related diseases.

This study only evaluated BERT-based pretrained language models for gene and protein disambiguation. Large language models have recently shown strong performance on many NLP tasks, but they are less predictable in output and cost more to run, especially via API and on long documents like those in CoDiet. Future work could explore how well these models perform on this disambiguation task.

## CONCLUSION

In conclusion, we investigated gene and protein entity disambiguation using several pretrained language models on the CoDiet corpus. CoDiet is one of the few biomedical corpora that annotates gene and protein entities as separate categories, rather than grouping them into a single type or using overlapping annotations. Our results show that pretrained language models can learn to differentiate them well, even though gene and protein entities share the same name in biomedical text. We also compared performance on CoDiet with JNLPBA. This comparison showed that model performance across corpora is affected not only by how well the model recognises entities, but also by differences in annotation guidelines. The separate annotation for gene and protein in CoDiet works well for this disambiguation task. Overall, this work shows that gene and protein entities can be effectively distinguished using pretrained language models, and CoDiet provides a useful resource for this task.

## ACKNOWLEDGMENTS

The CoDiet study has been accomplished through work of the staff at 17 different partners. A partial listing of colleagues in the CoDiet consortium follows (alphabetical, per partner):

AUTh (Aristotelio Panepistimio Thessalonikis): Olga Begou, Olga Deda, Helen Gika, Theodore Liapikos, Danai Rossiou, Georgios Theodoridis, Dimitrios Zaikis

AZTI (Fundacion Azti - AZTI Fundazioa): Sara Arranz, Mercedes Caro, Elena Santacruz, Itziar Tueros

BRUKER (Bruker Biospin SAS): Claire Cannet, Birk Schütz

CIBER (Consorcio Centro De Investigacion Biomedica En Red): Cristina Bouzas, Helmut Schroder, Antoni Sureda, Josep Tur Mari

CIC BIO (Asociacion Centro de Investigacion Cooperativa en Biociencias): Angela de Diego, Nieves Embade, Ruben Gil, Itziar Gil de la Pisa, Oscar Millet

CVUT (Ceske Vysoke Uceni Technicke V Praze): Fadwa Idlahcen, Ondrej Kuzelka, Jakub Marecek, Petr Ryšavý, He Xiaoyu

ICL (Imperial College London): Marta Archanco, Ivana Balkan, Donghee Choi, Dorota Cieslak-Jones, Aygul Dagbasi, Ben Davis, Pietro Ferraro, Gary Frost, Isabel Garcia Perez, Stamatia Giannarou, Alexandra Halbish Rayner, Monica Hill, Antoine Lain, Benny Lo, Po-Wen Lo, Heather Lodge, Baichen Lu, Siobhan Markus, George Mylonas, Jack Olney, Joram Posma, Marek Rei, Adrian Rubio, Franco Sassi, Robert Shorten, Cristina Taddei, Martina Tashkova, Jingmin Zhu

ISS (Istituto Superiore Di Sanita): Anna Ceccarelli, Valentina De Cosmi, Marco Silano MIC (Microcaya): Ines Barretxeguren, Sabin Linaza, Natalia Zaldua

NKUA (Ethniko Kai Kapodistriako Panepistimio Athinon): Dimitrios Gunopulos, Vana Kalogeraki, Lydia Themeli, Dimitris Tomaras, Kleopatra Markou

NOT (University of Nottingham): Tim Beck, Yajie Gu, Thomas Rowlands SCI (Sciensano): Jessie Van Kerckhove, Stephanie Vandevijvere

TAI (Tervise Arengu Instituut (National Institute for Health Development)): Diva Eeensoo, Marit Priinits TEAGASC (TEAGASC - Agriculture and Food Development Authority): Paul Cotter, Oksana Mazur, Orla O’Sullivan

TECHNION (TECHNION - Israel Institute of Technology): Mark Davison, Mark Kozdoba, Shie Mannor, Binyamin Perets, Adaia Shiboleth

UNITN (University of Trento): Gabriel Baldanzi, Akshay Gaike, Federica Pinto, Nicola Segata

UVEG (Universitat de Valencia): Oscar Coltell Simón, Dolores Corella, Rebeca Fernandez, Carolina Ortega, Olga Portoles, Angeles Sanchis, Jose Sorli

ChatGPT (OpenAI, https://chatgpt.com, GPT-5.5) was used to assist with grammar checking and proofreading during manuscript preparation.

## DATA AVAILABILITY

The code is available at https://github.com/omicsNLP/geneProt_Disambiguation. The CoDiet gold public and private corpora used in this study are available on Zenodo at https://doi.org/10.5281/zenodo.17610205. Benchmark evaluations on CoDiet gold private dataset were conducted via our Codabench evaluation task (https://www.codabench.org/competitions/11676/). The JNLPBA corpus is publicly available from the National Centre for Text Mining (NaCTeM) at the University of Manchester: training set at http://www.nactem.ac.uk/GENIA/current/Shared-tasks/JNLPBA/Train/Genia4ERtraining.tar.gz and test set at http://www.nactem.ac.uk/GENIA/current/Shared-tasks/JNLPBA/Evaluation/Genia4ERtest.tar.gz.

