## Supplementary Material for "Same name, different entity: disambiguating genes and proteins with pretrained language models: a CoDiet study"

**[1]Centre for Health Informatics, School of Medicine, University of Nottingham, NG7 2RD, Nottingham, United Kingdom**
**[2]Section of Bioinformatics, Division of Systems Medicine, Department of Metabolism, Digestion and Reproduction, Imperial College London, W12 0NN, London, United Kingdom**
**[3]School of Computer Science and Engineering, Pusan National University, Busan, South Korea**
**[4]Department of Computing, Imperial College London, SW7 2AZ, London, United Kingdom**
**[5]CoDiet Project, https://www.codiet.eu/**

Corresponding author:
Tim Beck[1]

Email address: tim.beck@nottingham.ac.uk


This section presents additional results that supplement the main text. Table S1 and Table S2 report the micro-averaged precision, recall, and F1 score for within-corpus evaluation on the public CoDiet test set and JNLPBA, respectively, while Table S3 reports the same metrics for the private Gold CoDiet subset. For cross-corpus evaluation, Table S4 and Table S5 provide the overall macro- and micro-averaged scores under strict and relaxed matching on the public CoDiet test set, respectively. Table S6 presents the results under strict metrics for gene and protein entities, where all models are trained on JNLPBA and evaluated on the private CoDiet subset via Codabench evaluation task.

To better understand the entity overlap between the two corpora, Table S7 lists the frequency of the top 10 shared gene and protein entities, illustrating how the same entities occur at different frequencies in CoDiet and JNLPBA. Table S8 and Table S9 extend this comparison by separately ranking the most frequent entities in each corpus, which highlights the different domain focus of CoDiet and JNLPBA as discussed in the main text.

**Table S1.** Entity classification results for overall micro-averaged results on public CoDiet corpus. All models are trained and evaluated on the public CoDiet corpus. Best results are in bold, and second highest are underlined.

| Model | Max Len | Overall | | |
|---|---|---|---|---|
| | | P | R | F1 |
| BioBERT-base | 256 | 0.777 | 0.793 | 0.785 |
| | 512 | 0.776 | 0.818 | 0.796 |
| BioBERT-large | 256 | 0.767 | 0.777 | 0.772 |
| | 512 | 0.786 | 0.810 | 0.798 |
| Bio_ClinicalBERT | 128 | 0.746 | 0.701 | 0.723 |
| | 256 | 0.730 | 0.698 | 0.714 |
| | 512 | 0.736 | 0.752 | 0.744 |
| BioMedBERT | 256 | 0.802 | <u>0.852</u> | <u>0.826</u> |
| | 512 | 0.796 | 0.848 | 0.821 |
| Clinical-Longformer | 1024 | 0.732 | 0.769 | 0.750 |
| | 2048 | 0.615 | 0.771 | 0.684 |
| BioLinkBERT-base | 256 | 0.792 | 0.834 | 0.813 |
| | 512 | **0.827** | **0.854** | **0.840** |
| BioLinkBERT-large | 256 | <u>0.811</u> | 0.838 | 0.824 |
| | 512 | 0.804 | 0.808 | 0.806 |

**Table S2.** Entity classification results for overall micro-averaged results on the JNLPBA corpus. All models are trained and evaluated on the JNLPBA corpus. Best results are in bold, and second highest are underlined.

| Model | Max Len | Overall | | |
|---|---|---|---|---|
| | | P | R | F1 |
| BioBERT-base | 256 | 0.652 | 0.793 | 0.715 |
| | 512 | 0.652 | 0.812 | 0.723 |
| BioBERT-large | 256 | 0.665 | 0.808 | 0.729 |
| | 512 | 0.670 | 0.792 | 0.725 |
| Bio_ClinicalBERT | 128 | 0.627 | 0.801 | 0.703 |
| | 256 | 0.645 | 0.785 | 0.708 |
| | 512 | 0.655 | 0.786 | 0.715 |
| BioMedBERT | 256 | <u>0.681</u> | 0.808 | 0.740 |
| | 512 | <u>0.681</u> | 0.808 | 0.739 |
| Clinical-Longformer | 1024 | 0.659 | 0.814 | 0.728 |
| | 2048 | 0.618 | 0.789 | 0.693 |
| BioLinkBERT-base | 256 | 0.674 | <u>0.824</u> | 0.741 |
| | 512 | **0.688** | 0.821 | <u>0.749</u> |
| BioLinkBERT-large | 256 | **0.688** | **0.826** | **0.751** |
| | 512 | 0.679 | 0.813 | 0.740 |

**Table S3.** Entity classification results for overall micro-averaged results on private Gold CoDiet corpus. All models are trained on the public CoDiet and evaluated on the private CoDiet corpus. Results are obtained by submission to Codabench for evaluation. Best results are in bold, and second highest are underlined.

| Model | Max Len | Overall | | |
| --- | --- | --- | --- | --- |
| | | P | R | F1 |
| Baseline Electrum | - | - | - | - |
| BioBERT-base | 256 | 0.770 | 0.690 | 0.728 |
| | 512 | 0.775 | 0.742 | 0.758 |
| BioBERT-large | 256 | 0.756 | 0.708 | 0.732 |
| | 512 | 0.781 | 0.729 | 0.754 |
| Bio_ClinicalBERT | 128 | 0.709 | 0.600 | 0.650 |
| | 256 | 0.751 | 0.657 | 0.701 |
| | 512 | 0.747 | 0.717 | 0.732 |
| BioMedBERT | 256 | $\underline{0.787}$ | 0.755 | 0.771 |
| | 512 | 0.774 | 0.755 | 0.764 |
| Clinical-Longformer | 1024 | 0.767 | 0.734 | 0.750 |
| | 2048 | 0.672 | 0.742 | 0.705 |
| BioLinkBERT-base | 256 | 0.776 | $\underline{0.764}$ | 0.770 |
| | 512 | 0.785 | **0.785** | **0.785** |
| BioLinkBERT-large | 256 | 0.774 | 0.743 | 0.758 |
| | 512 | **0.798** | $\underline{0.764}$ | $\underline{0.780}$ |

**Table S4.** Cross-corpus evaluation results (**strict metrics** - Precision/Recall/F1) for macro- and micro-averaged results across models, reported separately for each entity type. ‘Train→Test’ represents the direction of cross-corpus transfer, where the model is trained on one corpus and evaluated on the other. The best results for both CoD→JNL and JNL→CoD are in bold, and second highest are underlined. CoD = CoDiet; JNL = JNLPBA.

| Model | Max Len | Train→Test | Macro | | | Micro | | |
|---|---|---|---|---|---|---|---|---|
| | | | P | R | F1 | P | R | F1 |
| BioBERT-base | 256 | CoD→JNL | 0.277 | 0.183 | 0.220 | 0.402 | 0.269 | 0.322 |
| | | JNL→CoD | 0.198 | 0.401 | 0.265 | 0.250 | 0.504 | 0.335 |
| | 512 | CoD→JNL | 0.240 | 0.178 | 0.205 | 0.360 | 0.264 | 0.305 |
| | | JNL→CoD | 0.282 | 0.485 | 0.355 | 0.326 | 0.539 | 0.406 |
| BioBERT-large | 256 | CoD→JNL | 0.262 | 0.173 | 0.202 | 0.314 | 0.230 | 0.266 |
| | | JNL→CoD | 0.237 | 0.594 | 0.339 | 0.270 | 0.675 | 0.386 |
| | 512 | CoD→JNL | 0.284 | 0.192 | 0.228 | 0.401 | 0.277 | 0.327 |
| | | JNL→CoD | 0.241 | 0.548 | 0.325 | 0.268 | 0.571 | 0.365 |
| Bio_ClinicalBERT | 128 | CoD→JNL | 0.250 | 0.116 | 0.157 | 0.338 | 0.168 | 0.224 |
| | | JNL→CoD | 0.198 | 0.529 | 0.288 | 0.232 | 0.614 | 0.336 |
| | 256 | CoD→JNL | 0.238 | 0.121 | 0.159 | 0.316 | 0.175 | 0.225 |
| | | JNL→CoD | 0.195 | 0.381 | 0.258 | 0.256 | 0.504 | 0.340 |
| | 512 | CoD→JNL | 0.252 | 0.195 | 0.219 | 0.356 | 0.285 | 0.317 |
| | | JNL→CoD | 0.234 | 0.342 | 0.277 | 0.282 | 0.406 | 0.333 |
| BioMedBERT | 256 | CoD→JNL | 0.305 | 0.183 | 0.229 | 0.444 | 0.267 | 0.333 |
| | | JNL→CoD | 0.385 | **0.596** | 0.460 | 0.425 | 0.602 | 0.498 |
| | 512 | CoD→JNL | 0.306 | **0.245** | 0.271 | 0.420 | 0.348 | 0.381 |
| | | JNL→CoD | 0.389 | 0.567 | 0.459 | **0.450** | **0.632** | **0.526** |
| Clinical-Longformer | 1024 | CoD→JNL | 0.271 | 0.224 | 0.245 | 0.407 | 0.333 | 0.366 |
| | | JNL→CoD | 0.179 | 0.502 | 0.262 | 0.207 | 0.553 | 0.302 |
| | 2048 | CoD→JNL | 0.212 | 0.237 | 0.224 | 0.303 | 0.348 | 0.324 |
| | | JNL→CoD | 0.170 | 0.376 | 0.234 | 0.209 | 0.453 | 0.286 |
| BioLinkBERT-base | 256 | CoD→JNL | 0.312 | 0.148 | 0.199 | 0.424 | 0.210 | 0.281 |
| | | JNL→CoD | 0.324 | 0.475 | 0.385 | 0.392 | 0.572 | 0.465 |
| | 512 | CoD→JNL | **0.313** | 0.241 | **0.272** | **0.459** | **0.356** | **0.401** |
| | | JNL→CoD | 0.379 | 0.578 | 0.455 | 0.429 | 0.622 | 0.508 |
| BioLinkBERT-large | 256 | CoD→JNL | 0.257 | 0.136 | 0.173 | 0.311 | 0.177 | 0.225 |
| | | JNL→CoD | 0.403 | 0.519 | 0.452 | 0.435 | 0.529 | 0.477 |
| | 512 | CoD→JNL | 0.285 | 0.151 | 0.193 | 0.355 | 0.194 | 0.251 |
| | | JNL→CoD | **0.413** | 0.580 | **0.480** | 0.440 | 0.576 | 0.499 |

**Table S5.** Cross-corpus evaluation results (**relaxed metrics** - Precision/Recall/F1) for macro- and micro-averaged results across models, reported separately for each entity type. ‘Train→Test’ represents the direction of cross-corpus transfer, where the model is trained on one corpus and evaluated on the other. The best results for both CoD→JNL and JNL→CoD are in bold, and second highest are underlined. CoD = CoDiet; JNL = JNLPBA.

| Model | Max Len | Train→Test | Macro | | | Micro | | |
|---|---|---|---|---|---|---|---|---|
| | | | P | R | F1 | P | R | F1 |
| BioBert-base | 256 | CoD→JNL | 0.570 | 0.379 | 0.456 | 0.668 | 0.437 | 0.528 |
| | | JNL→CoD | 0.279 | 0.559 | 0.371 | 0.324 | 0.632 | 0.428 |
| | 512 | CoD→JNL | **0.592** | 0.403 | 0.478 | 0.657 | 0.471 | 0.549 |
| | | JNL→CoD | 0.386 | 0.662 | 0.485 | 0.418 | 0.679 | 0.517 |
| BioBert-large | 256 | CoD→JNL | 0.520 | 0.420 | 0.440 | 0.572 | 0.406 | 0.475 |
| | | JNL→CoD | 0.297 | **0.734** | 0.423 | 0.325 | **0.803** | 0.463 |
| | 512 | CoD→JNL | 0.573 | 0.409 | 0.475 | 0.658 | 0.447 | 0.533 |
| | | JNL→CoD | 0.303 | 0.694 | 0.409 | 0.333 | 0.696 | 0.451 |
| Bio_ClinicalBERT | 128 | CoD→JNL | 0.532 | 0.273 | 0.356 | 0.613 | 0.291 | 0.395 |
| | | JNL→CoD | 0.263 | 0.689 | 0.380 | 0.292 | 0.762 | 0.423 |
| | 256 | CoD→JNL | 0.544 | 0.319 | 0.395 | 0.617 | 0.328 | 0.428 |
| | | JNL→CoD | 0.314 | 0.582 | 0.407 | 0.347 | 0.669 | 0.457 |
| | 512 | CoD→JNL | 0.569 | 0.456 | 0.505 | 0.648 | 0.498 | 0.563 |
| | | JNL→CoD | 0.363 | 0.532 | 0.431 | 0.405 | 0.574 | 0.475 |
| BioMedBERT | 256 | CoD→JNL | 0.578 | 0.339 | 0.428 | 0.686 | 0.407 | 0.511 |
| | | JNL→CoD | 0.476 | 0.732 | 0.568 | 0.518 | 0.723 | 0.603 |
| | 512 | CoD→JNL | 0.583 | 0.503 | **0.536** | 0.673 | 0.548 | **0.604** |
| | | JNL→CoD | 0.488 | 0.706 | 0.574 | **0.545** | 0.748 | **0.631** |
| Clinical-Longformer | 1024 | CoD→JNL | 0.571 | 0.442 | 0.497 | 0.650 | 0.524 | 0.580 |
| | | JNL→CoD | 0.247 | 0.694 | 0.362 | 0.278 | 0.728 | 0.402 |
| | 2048 | CoD→JNL | 0.459 | **0.514** | 0.484 | 0.547 | **0.597** | 0.571 |
| | | JNL→CoD | 0.264 | 0.583 | 0.362 | 0.295 | 0.618 | 0.399 |
| BioLinkBERT-base | 256 | CoD→JNL | 0.539 | 0.273 | 0.359 | 0.651 | 0.316 | 0.425 |
| | | JNL→CoD | 0.431 | 0.631 | 0.512 | 0.480 | 0.694 | 0.567 |
| | 512 | CoD→JNL | 0.586 | 0.451 | 0.510 | **0.688** | 0.526 | 0.596 |
| | | JNL→CoD | 0.464 | 0.704 | 0.557 | 0.514 | 0.735 | 0.605 |
| BioLinkBERT-large | 256 | CoD→JNL | 0.555 | 0.347 | 0.409 | 0.615 | 0.338 | 0.437 |
| | | JNL→CoD | 0.518 | 0.665 | 0.580 | 0.543 | 0.656 | 0.594 |
| | 512 | CoD→JNL | 0.557 | 0.332 | 0.404 | 0.632 | 0.339 | 0.442 |
| | | JNL→CoD | **0.506** | 0.706 | **0.587** | 0.529 | 0.688 | 0.598 |

**Table S6.** Cross-corpus evaluation results (**strict metrics** - Precision/Recall/F1) for gene and protein entity types across models, where all models are trained on JNLPBA and evaluated on the private CoDiet subset. The best results are in bold, and second highest are underlined.

| Model | Max Len | Gene | | | Protein | | |
| --- | --- | --- | --- | --- | --- | --- | --- |
| | | P | R | F1 | P | R | F1 |
| BioBert-base | 256 | 0.073 | 0.121 | 0.091 | 0.362 | 0.597 | 0.450 |
| | 512 | 0.202 | 0.271 | 0.232 | 0.418 | 0.570 | 0.483 |
| BioBert-large | 256 | 0.143 | 0.246 | 0.181 | 0.371 | 0.709 | 0.487 |
| | 512 | 0.114 | 0.285 | 0.163 | 0.394 | 0.572 | 0.467 |
| Bio_ClinicalBERT | 128 | 0.132 | 0.232 | 0.168 | 0.319 | 0.661 | 0.430 |
| | 256 | 0.146 | 0.148 | 0.147 | 0.364 | 0.609 | 0.456 |
| | 512 | 0.150 | 0.179 | 0.164 | 0.399 | 0.493 | 0.441 |
| BioMedBERT | 256 | 0.203 | 0.326 | 0.251 | **0.573** | 0.642 | 0.605 |
| | 512 | 0.207 | 0.320 | 0.251 | 0.560 | **0.721** | **0.630** |
| Clinical-Longformer | 1024 | 0.110 | 0.230 | 0.149 | 0.275 | 0.525 | 0.361 |
| | 2048 | 0.106 | 0.147 | 0.123 | 0.284 | 0.460 | 0.352 |
| BioLinkBERT-base | 256 | 0.191 | 0.217 | 0.203 | 0.463 | 0.636 | 0.536 |
| | 512 | 0.186 | 0.300 | 0.230 | 0.501 | 0.662 | 0.570 |
| BioLinkBERT-large | 256 | 0.268 | 0.330 | 0.295 | 0.543 | 0.579 | 0.560 |
| | 512 | **0.275** | **0.339** | **0.304** | 0.521 | 0.615 | 0.564 |

**Table S7.** Frequency differences of top-10 shared gene and protein entities between CoDiet and JNLPBA (ranked by CoDiet frequency).

**(a)** Gene Entities

| Entity | CoDiet | JNLPBA |
| --- | --- | --- |
| vegf | 23 | 1 |
| bcl-2 | 11 | 4 |
| il-8 | 9 | 1 |
| nfkb1 | 7 | 1 |
| il-12 | 7 | 1 |
| il-10 | 6 | 1 |
| taqi | 4 | 1 |
| cd11c | 4 | 4 |
| igf2 | 4 | 1 |
| il-6 | 3 | 3 |

**(b)** Protein Entities

| Entity | CoDiet | JNLPBA |
| --- | --- | --- |
| insulin | 1669 | 8 |
| ldl | 450 | 9 |
| crp | 226 | 1 |
| lipoprotein | 165 | 1 |
| albumin | 162 | 3 |
| il-6 | 120 | 153 |
| hdl-cholesterol | 106 | 1 |
| glut4 | 105 | 2 |
| lipoproteins | 104 | 1 |
| cd36 | 98 | 14 |

**Table S8.** Top-20 most frequent gene entities in CoDiet and JNLPBA. Frequencies are reported independently for each corpus.

| Rank | CoDiet Entity (Freq) | JNLPBA Entity (Freq) |
|---|---|---|
| 1 | amy1 (134) | il-2 promoter (109) |
| 2 | 16s rrna (113) | ltr (99) |
| 3 | enho (68) | c-fos (83) |
| 4 | cd36 (67) | mrna (80) |
| 5 | ppar$\delta$ (58) | c-jun (75) |
| 6 | nbea+/− (58) | promoter (65) |
| 7 | foxo1 (57) | promoters (59) |
| 8 | atp1a1 (55) | il-2 gene (57) |
| 9 | apoe (54) | genes (45) |
| 10 | amy1a (49) | hiv-1 ltr (43) |
| 11 | ppar$\alpha$ (45) | enhancer (37) |
| 12 | srebp-1c (43) | reporter gene (37) |
| 13 | pparg (42) | long terminal repeat (32) |
| 14 | htt (40) | cytokine genes (32) |
| 15 | agpat6 (38) | binding sites (30) |
| 16 | fasn (37) | c-myc (27) |
| 17 | lpl (34) | cp (27) |
| 18 | pon1 (34) | cdna (25) |
| 19 | gckr (33) | ap-1 site (24) |
| 20 | mthfr (33) | promoter region (22) |

**Table S9.** Top-20 most frequent protein entities in CoDiet and JNLPBA. Frequencies are reported independently for each corpus.

| Rank | CoDiet Entity (Freq) | JNLPBA Entity (Freq) |
|---|---|---|
| 1 | insulin (1669) | nf-kappa b (932) |
| 2 | hdl-c (840) | nf-kappab (632) |
| 3 | ldl-c (733) | il-2 (596) |
| 4 | hdl (515) | transcription factors (383) |
| 5 | leptin (463) | il-4 (366) |
| 6 | ldl (450) | ap-1 (356) |
| 7 | apob (348) | transcription factor (314) |
| 8 | hba1c (329) | tnf-alpha (282) |
| 9 | adiponectin (272) | ifn-gamma (260) |
| 10 | glp-1 (261) | cytokines (248) |
| 11 | crp (226) | il-10 (207) |
| 12 | hdl cholesterol (222) | glucocorticoid receptor (206) |
| 13 | ldl cholesterol (192) | cytokine (201) |
| 14 | lipoprotein (165) | tax (197) |
| 15 | alt (165) | tcr (184) |
| 16 | albumin (162) | stat3 (174) |
| 17 | ast (137) | gr (170) |
| 18 | vldl (126) | nfat (166) |
| 19 | il-6 (120) | glucocorticoid receptors (154) |
| 20 | tnf-$\alpha$ (108) | pkc (154) |
